# Mapping neuroanatomical heterogeneity in alcohol use disorder to assess whether structural variation is discrete or continuous

**DOI:** 10.64898/2026.12.06.771389

**Authors:** Brianna Austin, Danielle L Kurtin, Pedro Mediano, Louise M Paterson, Anthony Juliano, Devarshi Pancholi, McKinney Pitts, Kent Hutchison, Vince Calhoun, Eric Claus, Chiang-Shan Li, Rajita Sinha, Dick Veltman, Maartje Luijten, Martine Groefsema, Reinout Wiers, Lianne Schmaal, Julianne Flanagan, Jane Joseph, Jonathan Ipser, Nicola Canessa, Reza Momenan, David Goldman, Ramiro Salas, Kirsten Morley, Katie Witkiewitz, William Mellick, James Prisciandaro, Anneke Goudriaan, Markus Heilig, Lara Ray, Patrick Bach, Sabine Vollstädt-Klein, Bernd Lenz, Falk Kiefer, Andreas Heinz, Hugh Garavan, Anne Lingford Hughes, Samuel Turton

**Affiliations:** Division of Psychiatry, Department of Brain Sciences, Faculty of Medicine, Imperial College London, London, UK; Department of Computing, Faculty of Engineering, Imperial College London, London, UK; Department of Psychiatry, University of Vermont, Burlington, USA; Department of Psychiatry, University of Colorado Anschutz Medical Campus, Aurora, USA; Center for Translational Research in Neuroimaging and Data Science, Georgia State University, Georgia Institute of Technology, and Emory University, Atlanta, USA; Department of Biobehavioral Health, The Pennsylvania State University, University Park, USA; Department of Psychiatry, Yale School of Medicine, Yale University, New Haven, USA; Department of Psychiatry, Amsterdam UMC, Amsterdam, the Netherlands; Behavioural Science Institute, Radboud University, Nijmegen, the Netherlands; Developmental Psychology, Faculty of Social and Behavioural Sciences, University of Amsterdam, Amsterdam, the Netherlands; Centre for Youth Mental Health, The University of Melbourne, Melbourne, Australia; Orygen, Melbourne, Australia; Department of Psychiatry and Behavioral Sciences, Medical University of South Carolina, Charleston, USA; Department of Neuroscience, Medical University of South Carolina, Charleston, USA; Department of Psychiatry and Mental Health, University of Cape Town, Cape Town, South Africa; Istituti Clinici Scientifici Maugeri IRCCS, Cognitive Neuroscience Laboratory of Pavia Institute, 27100 Pavia, Italy; ICoN Center, Scuola Universitaria Superiore IUSS, 27100 Pavia, Italy; National Institute on Alcohol Abuse and Alcoholism, National Institutes of Health, Bethesda, USA; Menninger Department of Psychiatry and Behavioral Sciences, Baylor College of Medicine, Houston, USA; Specialty of Addiction Medicine, Faculty of Medicine and Health, The University of Sydney, Sydney, Australia; Department of Psychology and Center on Alcohol, Substance use, And Addictions, University of New Mexico, Albuquerque, USA; Department of Addictive Behaviour and Addiction Medicine, Central Institute of Mental Health, Medical Faculty Mannheim, Heidelberg University, Mannheim, Germany; German Center for Mental Health (DZPG), partner site Mannheim-Heidelberg-Ulm, Germany; Mannheim Center for Translational Neurosciences (MCTN), Medical Faculty Mannheim, Heidelberg University, Mannheim, Germany; Center for Social and Affective Neuroscience, Department of Biomedical and Clinical Sciences, Linköping University, Linköping, Sweden; Department of Psychology, University of California, Los Angeles, Los Angeles, USA; Department of Psychiatry and Neurosciences, Charité – Universitätsmedizin Berlin, Berlin, Germany

## Abstract

Alcohol use disorder (AUD) is a heterogeneous condition, with substantial variability in behavioural, clinical and physiological features. It remains unclear whether neuroanatomical heterogeneity in AUD reflects discrete subtypes or continuous variation. Here, we first identified neuroanatomical subtypes of reduced grey matter (GM) volume in AUD by performing dimensionality reduction and clustering; we then assessed whether patterns of reduced GM shared spatial relationships with maps of neurotransmitter density/availability and cognitive activation. We analysed structural T1 weighted magnetic resonance images of those with AUD (n=2037) and healthy controls (n=988) across 42 Enhancing NeuroImaging Genetics through Meta-Analysis Addiction Working Group consortium sites. Regional GM volume deviations (expressed as W-scores) in AUD were computed by linear mixed effects normative models fitted on HC, accounting for age, sex, estimated total intracranial volume, and FreeSurfer version as fixed effects, and site as a random intercept. Two neuroanatomical subtypes of AUD were identified using full empirical Bayes adjustment, 15-dimensional UMAP and K=2 K-means clustering. Subtype 1 (n=1071, 52.6%) showed relatively preserved regional volumes (mean regional W-score=0.02), and Subtype 2 (n=966, 47.4%) with widespread lower regional volumes (mean regional W-score=−0.65). However, global mean adjusted W-score alone nearly reproduced subtype assignments, while regional information provided minimal additional discrimination (ΔAUC=0.003, 95% CI=−0.002 to 0.009). The cortical PC1 loading pattern showed spatial associations with normative NMDA, CB1 and mGluR5 receptor maps (FDR-adjusted p=0.022–0.026), whereas no significant multivariate association was identified with cognitive maps. Our findings suggest AUD neuroanatomical heterogeneity was organised predominantly along a continuum rather than into discrete subtypes.

## 1. Introduction

Alcohol use disorder (AUD) is a highly heterogeneous condition that ranges from mild to severe, with substantial variability in clinical, physical, and physiological features (Litten, 2015). This variability also extends to the neurobiological and psychiatric effects of AUD, including the toxic effects of alcohol consumption, excitotoxicity during alcohol withdrawal, dysregulated GABA and glutamate function, dietary deficiencies (e.g. thiamine) and repeated traumatic brain injuries (TBIs) (Quelch, Roderique Davies, and John, 2023; Zahr, Kaufman, and Harper, 2011). These brain changes result in a range of cognitive and functional deficits, known as alcohol related brain damage (ARBD) (Quelch, Roderique Davies, and John, 2023; Zahr, Kaufman, and Harper, 2011). The estimated prevalence of ARBD in the general population is 0.5% to 1.5%, and up to 30% in heavy drinkers. However, this is likely to be an underestimate due to the lack of awareness about ARBD, diagnostic uncertainty/variability and the heterogeneity in causative pathology and clinical presentation. Collectively, there is an unmet clinical need in the identification and subsequent treatment of individuals with ARBD (Quelch, Roderique Davies, and John, 2023; Zahr, Kaufman, and Harper, 2011).

Neuroimaging is one potential tool to further aid the identification and diagnosis of ARBD (Wilson et al., 2014). One approach is to identify whether subtypes of AUD exist, each characterized by distinct patterns of brain alterations. Subsequently, the pattern of atrophy in each subtype can be related to other neurobiological or cognitive features associated with ARBD, or AUD more broadly. For example, previous work has shown different psychiatric and neurological conditions share spatial relationships in areas of altered brain function with the availability of neurotransmitters (Hansen et al., 2022). We previously applied a similar approach to assess the extent to which disrupted brain function in people with opioid use disorder was explained by dopaminergic or opioid receptor maps (Kurtin et al., 2026). Given reports of lower cortical grey matter volume in people with AUD vs healthy controls (HC), regional brain volume is a logical starting point for identifying subtypes. Studies have observed lower cortical thickness and grey matter volume across frontal, temporal, cingulate, and subcortical regions, all of which are implicated in processes disrupted by AUD (e.g., executive control, memory, reward processing and affective regulation) (Momenan et al., 2012; Zahr & Pfefferbaum, 2017; Guggenmos et al., 2018). However, these studies estimate the average difference between cases and healthy populations, and do not permit the characterisation of recurrent, distinct patterns of regional brain volume differences associated with AUD.

Normative modelling allows characterisation of the variability in regional brain volumes, rather than group averages. Normative modelling estimates the expected distribution of a phenotype in a reference population conditional on sources of variation, before quantifying the extent to which an individual’s measurements deviate from this expectation (Marquand et al., 2019; Rutherford et al., 2019). Normative modelling has characterised neurobiological heterogeneity in other psychiatric and neurological disorders (Wolfers et al., 2018; Zabihi et al., 2019). Structural MRI studies have shown individualised patterns of cortical deviation in cannabis, tobacco and cocaine use disorders, demonstrating that abnormalities observed at the group level may show limited spatial overlap between affected individuals (Martin et al., 2025; Ma et al., 2024; Han et al., 2026). However, normative approaches remain comparatively unexplored in AUD.

One barrier is that neuroimaging cohorts in addiction are typically too small for normative modelling and other large-scale data driven methods to characterise patterns of regional volume. The Enhancing NeuroImaging Genetics through Meta Analysis (ENIGMA) Addiction Working Group, a consortium of neuroimaging data, provides the power required to identify neuroimaging subtypes within AUD (Chye et al., 2020). ENIGMA data have already been used to show multivariate machine learning approaches can distinguish the neuroanatomical signature in AUD from HCs (Hahn et al., 2022).

In the present study, we used normative modelling of structural MRI data from the ENIGMA Addiction Working Group to investigate neuroanatomical heterogeneity in AUD. We assessed whether clustering identified subtypes of deviation in regional brain volume, and if so, whether subtypes were discrete or represented poles on a continuum of regional atrophy. We then evaluated whether subtypes showed spatial relationships between maps of cognitive activation and neurotransmitter availability. We hypothesised that AUD would be comprised of neuroanatomical subtypes, and that subtypes would show spatial relationships with maps of neurotransmitter availability and cognitive processes affected by AUD.

## 2. Materials and Methods

### 2.1. Participants

The study sample comprised of individuals from the ENIGMA Addiction Working Group, an international research consortium that pools neuroimaging and genomic data to study substance use disorders (Thompson et al., 2020). The final sample included 3,025 adults aged 18-65 from 42 sites, including 988 HCs and 2037 participants with AUD. AUD was defined using site specific Diagnostic and Statistical Manual of Mental Disorders or International Classification of Diseases diagnostic criteria; See Supplementary Methods 1.1. for more details on how AUD was defined, and in/exclusion criteria.

### 2.2. MRI acquisition and preprocessing

Structural T1 weighted MRI scans were processed using the fully automated FreeSurfer recon all pipeline (FreeSurfer v5.3.0 or v7.3.2). Preprocessing included non-uniformity correction, Talairach transformation, skull stripping, segmentation of cortical and subcortical structures, and reconstruction of the white and pial cortical surfaces. Processed FreeSurfer outputs underwent standardised ENIGMA quality control, including automated outlier detection and visual inspection of cortical surface reconstructions and subcortical segmentations. Scanner model, sequence, repetition time, echo time, flip angle, acquisition matrix, voxel size and source citation are reported for each site, where available, in Supplementary Table S1.

### 2.3. Brain parcellation

Regional brain volumes were defined and parcellated according to the 88-region Desikan Killiany Atlas. We used 68 cortical regions (34 per hemisphere) and 10 subcortical or cerebellar volume measures per hemisphere derived from FreeSurfer’s automated subcortical segmentation. Estimated total intracranial volume (eTIV) was standardised using the HC mean and standard deviation.

### 2.4. Normative age function selection

Age function selection used HC only. Candidate B spline bases varied polynomial degrees (1-3) and basis degrees of freedom (3-5); excluding invalid combinations. Five-fold grouped cross-validation held complete HC sites between training and test folds. Regional volume was modelled as a function of the age basis, sex, standardised eTIV, and FreeSurfer version. Candidate functions were ranked by summed Gaussian log-likelihood across held-out sites and all 88 ROIs as the selection criterion. As held-out sites had no estimated random intercept, prediction used fixed effects only. The candidate with the largest summed held out log likelihood was used in the final normative models. See Supplementary Methods 1.4 for more details on normative model calibration and age function selection.

### 2.5. Linear mixed effect normative models

For participant *i*, ROI *r*, and acquisition site *s*(*i*), a normative linear mixed effects (LME) model was fitted using HCs only:

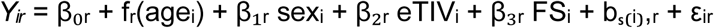

where

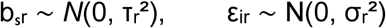

Here *Y_ir_* represents regional brain volume for participant *i* in ROI r; *f_r_*(*age_i_*) represents the selected age spline representation; *sex_i_* represents sex and *eTIV_i_* represents estimated total intracranial volume standardised using the HC mean and standard deviation (SD). The term *b_s_*_(_*_i_*_),*r*_ represents a partially pooled site-specific random intercept, with between site variance 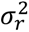, and *ε_ir_* represents participant level residual error with variance 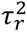 represents FreeSurfer 7.3.2 and *FS_i_* = 0 represents FreeSurfer 5.3.0. Site was represented as a partially pooled random intercept. As FreeSurfer version was nested within site, its fixed coefficient represented the average between version difference across HC contributing sites and could not be separated completely from all other systematic differences between those sites.

Models were estimated independently for the 88 ROIs using restricted maximum likelihood. Optimisation proceeded through Limited Memory Broyden Fletcher Goldfarb Shanno (L-BFGS), Broyden Fletcher Goldfarb Shanno (BFGS), conjugate gradient, Powell and Nelder–Mead only when the preceding optimiser failed to return a converged solution with positive random intercept variance. Convergence, random intercept variance, optimiser attempts and warnings were recorded for every ROI. No ordinary least squares (OLS) fallback was permitted as an unacceptable mixed model fit raised an ROI specific error.

Let the HC derived fixed effect prediction for participant *i* and ROI *r* be

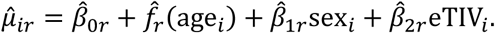

For an AUD participant from a site represented in the HC training data, the HC derived site-specific random intercept was included into the expected regional volume. The normative W-score was calculated as

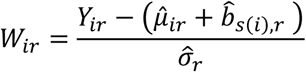

For AUD participants from sites without HC data, no site-specific normative intercept could be estimated. Therefore, the expected unobserved random intercept value was 0. As the site effect was unobserved rather than assumed to be absent, it’s estimated between site variance was included into the predictive variance:

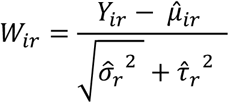

This allowed for AUD cases from sites without HC to be retained without estimating a healthy reference from the cases themselves. W-scores were expressed in standard deviation (SD) units relative to the healthy expectation after accounting for covariates. Negative values indicated lower-than-expected regional volume, whereas positive values indicated higher-than-expected volume. For example, W=-0.62 indicates a volume 0.62 SDs below the healthy expectation. See Supplementary Methods 1.4 for held out normative calibration and W-score denominator sensitivity analyses.

### 2.6. Dimensionality reduction and clustering

Neuroanatomical subtypes were identified using a nested cross-validation which used three outer and three inner folds, with participants stratified by site. A total of 252 candidate pipelines were evaluated, combining UMAP dimensionality reduction with K-means, agglomerative, spectral and Gaussian mixture model clustering (K=2–6), alongside HDBSCAN. Within each fold, empirical Bayes adjustment and UMAP were fitted exclusively on training data to minimise information leakage. Candidate models were evaluated using held-out prediction strength and silhouette scores, subject to minimum cluster size and site-association criteria (Cramér’s V≤0.15). The nested procedure generated out-of-fold subtype assignments for all participants, ensuring that each participant was excluded from model fitting and selection when their assignment was generated. A separate five-fold cross-validation selected the final pipeline, which was refitted to all 2,037 AUD participants for descriptive analyses. Full hyperparameter specifications, model selection, and validation criteria are provided in Supplementary Methods 1.3 and 1.5-1.6.

### 2.7. Assessment of continuous versus categorical neuroanatomical organisation

To determine whether the clustering results represented distinct separable neuroanatomical groups or a division of continuous variation, a post-hoc continuum analysis using the final empirical bayes adjusted 88 region W-score matrix was performed. Let W*_ir_ denote the adjusted signed W-score for participant *i* and region *r*. Each participant’s global mean adjusted W-score was calculated as:

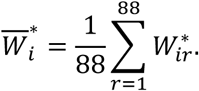

More negative values represented a greater overall burden of lower-than-expected regional volume, whilst values closer to 0 indicates volumes closer to the HC expectations. These values represented cross-sectional deviations from the HC normative expectation and did not imply longitudinally measured atrophy.

Principal Component Analysis (PCA) was fitted onto the 88-region matrix. For participant *i* the first principal component score was:

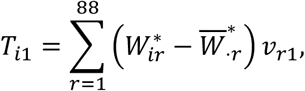

where v_1_ represents the PC1 loading for region *r* and 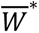 is the sample mean adjusted W-score for that region. As the sign of a principal component (PC) is arbitrary, the first principal component (PC1) was oriented so that:

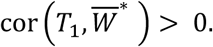

As a result, more negative PC1 scores represented the lower-than-expected regional volumes. Then, the proportion of total regional variance was explained by PC1 and the Pearson correlation between PC1 scores and global neuroanatomical severity.

If evidence of a division of continuous variation, we examined whether participants formed distinct groups along this dimension. Here, groups were operationalised as evidence of multimodality, defined as two or more distributional peaks separated by a trough. Hartigan’s dip test was applied to PC1 scores and participant average mean adjusted W-scores, with Monte Carlo p-values were estimated from 10,000 samples generated under the unimodal null hypothesis. Kernel density estimates and one-, two-, and three-component Gaussian mixture models provided additional descriptive diagnostics, without interpreting mixture components as biological subtypes.

Fivefold within site cross fitting assessed whether cluster assignments could be predicted from PC1, global mean W-score, or regional information beyond the global mean. Within each outer fold, EB adjustment, and PCA were fitted on training data only. Logistic regression models predicted cluster assignment using: (i) PC1 alone, (ii) global mean W-score, or (iii) global mean W-score + 88 regional deviations from each participant’s global mean. Regularisation strength for the regional model was selected through four-fold inner cross validation. Performance was quantified using pooled out of fold area under the receiver operating characteristic curve (AUC). Differences in AUC were accompanied by 95% percentile intervals from 10,000 site level bootstrap resamples which complete sites were sampled with replacement. Therefore, a site could be represented more than once or omitted from a given bootstrap sample. This preserved the dependence between participants from the same site and quantified uncertainty in model performance across sites. The primary outcome for these prediction analyses was the set of subtype assignments generated during the previously described nested clustering analysis. Specifically, each participant’s target label had been assigned by an outer fold clustering pipeline in which that participant was excluded from EB estimation, UMAP fitting, clustering model selection and hyperparameter selection, thereby reducing circularity.

### 2.8. Associating regional cortical volume and neurotransmitter density maps

PC1 loadings were oriented so that negative values represented greater volume reduction and restricted to the 68 Desikan-Killiany cortical parcels. Stability was assessed by refitting PCA in 1,000 site stratified participant samples and correlating each loading vector with the full sample solution using Spearman correlations.

Molecular maps were obtained using the *neuromaps* toolbox, transformed to *fsaverage10k* and parcellated to the 68-region Desikan-Killiany atlas (Markello et al., 2022). These maps represent normative spatial distributions of receptor availability across the cortex in controls. Spatial associations with the cortical PC1 loading pattern were quantified using Spearman correlations and tested with 10,000 Alexander-Bloch preserving cortical spatial autocorrelation rotations. We selected 16 positron emission tomography (PET) derived receptor maps with established relevance to severe alcohol use disorder, including glutamatergic NMDA, mGluR5, as well as cannabinoid CB1, GABA-A, μ-opioid and dopamine D2 receptors (Lingford-Hughes et al., 2014; Goodwani et al., 2017; Serrano & Natividad, 2022). Benjamini-Hochberg FDR correction was applied across the 16 maps, producing a spatial permutation p-value from the cortical rotations (p_spin_) and the FDR adjusted p-value were produced.

### 2.9. Associating regional cortical volume and NeuroSynth cognitive functional maps

Cognitive functional annotation used 123 meta-analytic NeuroSynth maps supplied in the Desikan Killiany space, matched to 68 cortical loadings (Luppi et al., 2025). A one-component partial least-squares analysis (PLS1) tested multivariate spatial associations between severity loadings and 123 cognitive maps after standardisation across parcels. Model performance was summarised by the correlation between PLS1 cognitive-pattern scores and severity loadings, variance explained and cross block covariance. Statistical significance was tested using 10,000 Alexander-Bloch rotations of the severity map, refitting PLS1 after each rotation. One-sided empirical spatial p-values used a +1 correction. Cognitive-term weights were evaluated with 10,000 bootstrap samples resampling homologous left-right parcel pairs; individual terms were interpreted only if the overall PLS component exceeded spatial-null expectations.

## 3. Results

### 3.1. Sample characteristics

Data was available from 3,025 participants from 42 ENIGMA Addiction Working Group sites, including 988 HC and 2,037 participants with AUD (Table 1). Of the 42 sites, 23 contributed both AUD and HC participants, 16 contributed AUD participants only, and 3 contributed HCs only.

**Table 1:** Demographic characteristics of the dataset. Values are presented as mean (standard deviation), range, or number (percentage) as appropriate. Percentages were calculated within each study group. Site counts represent the number of unique sites contributing participants to each group. As 23 sites contributed both HC and AUD participants, the overall number of sites is not the sum of the group specific counts. *SD, standard deviation.

| **Characteristic** | **Overall** | **HC** | **AUD** |
|---|---|---|---|
| **Participants, n** | 3,025 | 988 | 2,037 |
| **Unique contributing sites, n** | 42 | 26 | 39 |
| **Age, years, mean (SD)** | 37.83 (12.35) | 37.10 (12.56) | 38.18 (12.23) |
| **Female, n (%)** | 1,058 (35.0) | 406 (41.1) | 652 (32.0) |
| **Male, n (%)** | 1,967 (65.0) | 582 (58.9) | 1,385 (68.0) |

### 3.2. Two neuroanatomical subtypes of AUD were identified

Clustering identified 2 neuroanatomical subtypes of AUD; subtype 1 (global W-score mean= 0.020, median= -0.028) comparatively close to the healthy normative, and subtype 2 characterised by widespread lower regional volumes (global W-score mean=-0.652, median= −0.612) (Table 2). Subtype 2 had a lower mean W-score than subtype 1 in all 88 ROIs with the largest standardised regional differences observed in right superior temporal and middle cortices, left superior frontal, temporal, and middle cortices. Other prominent differences involved lateral and medial orbitofrontal cortex, bilateral precuneus, rostral middle frontal cortex, insula, inferior parietal cortex and amygdala (Figure 1). Cluster subtype assignment was not significantly associated with site or FreeSurfer version (Table 2). See Supplementary Results 2.6-2.9 for results about model selection, clustering stability, and sensitivity analyses.

**Figure 1:**
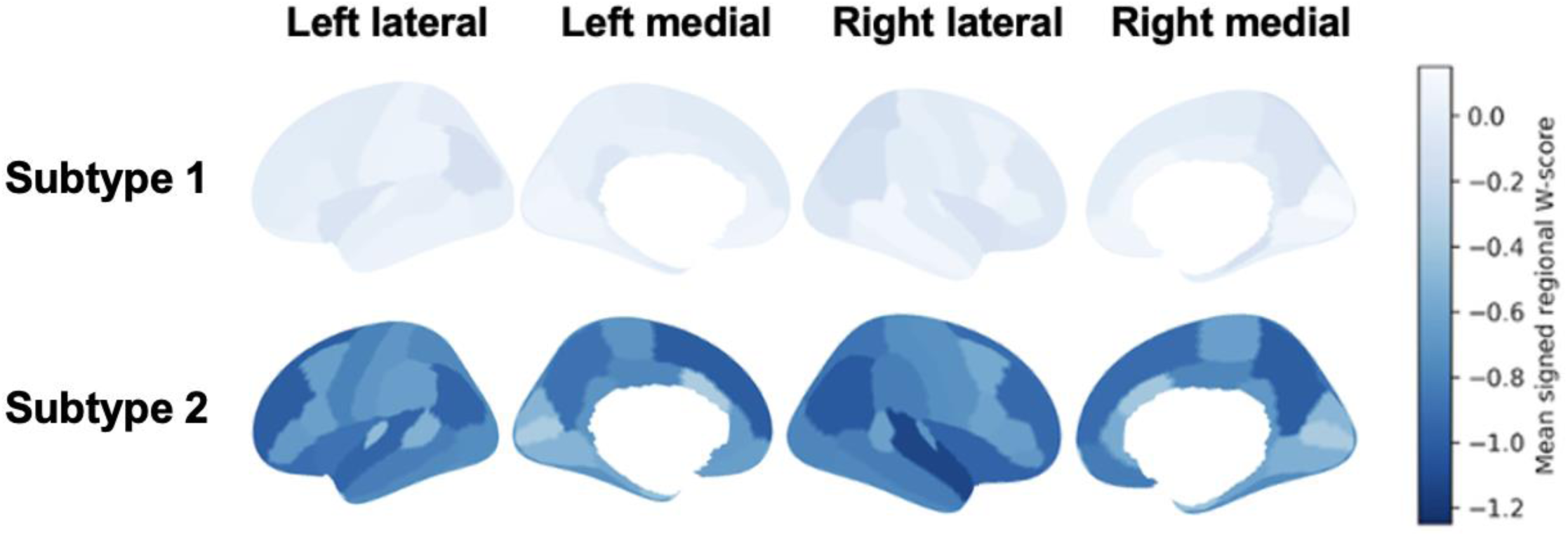
Cortical surface maps of neuroanatomical AUD subtypes. Subtype 1 was close to the HC normative on average and Subtype 2 showed widespread lower volumes in all 88 ROIs. Four cortical surface views are presented for each subtype. Negative W-score values indicate lower volume compared with HCs. The surface maps show the 68 cortical Desikan-Killiany regions, subcortical regions are not displayed. Uncoloured areas on the medial surfaces represent the cortical medial wall which is not included in the atlas parcellations.

**Table 2:** Summary of the selected model and validation.

| **Measure** | **Result** |
|---|---|
| Selected model | Full EB; 15 D UMAP; 15 neighbours; K means, K = 2 |
| Silhouette Score | 0.441 |
| Site Cramer's V (p value) | V=0.114 (0.915) |
| FreeSurfer version Cramer's V (p value) | V=0.019 (0.398) |
| Mean 20 seed ARI (range) | 0.928 (0.889-1.000) |
| Mean 10,000 bootstrap ARI (95% interval) | 0.579 (0.471-0.671) |
| Shuffled feature null p value | 0.0099 |

### 3.3. The two neuroanatomical subtypes were organised primarily along a continuous neuroanatomical axis

PCA examined whether the two clusters represented distinct neuroanatomical subtypes or poles along a continuum. We defined the neuroanatomical axis as PC1 of the 88 EB adjusted regional W-scores. More negative PC1 scores indicated a greater overall burden of lower-than-expected regional volumes relative to the HC normative model. PC1 closely tracked the global mean adjusted W-score despite accounting for 24.3% of total regional W-score variance (r=0.997; Fig 2A). The two clusters differed in their PC1 scores distributions, with some overlap (Fig.2B).

**Figure 2:**
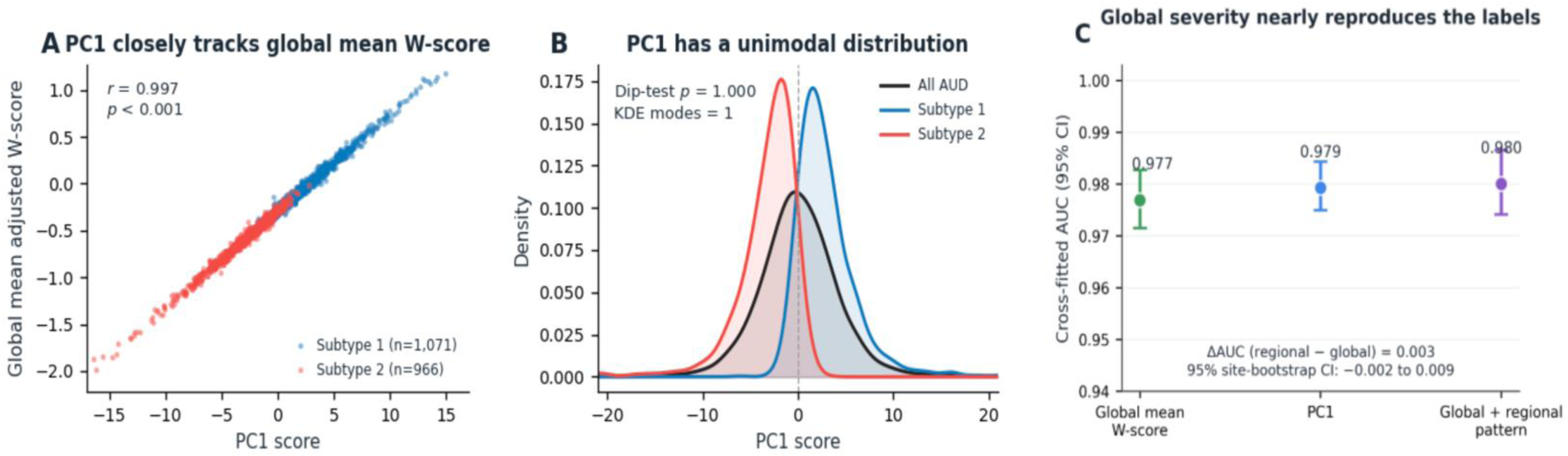
Neuroanatomical heterogeneity in AUD is organised predominantly along a continuous severity axis. **A)** Association between PC1 scores and global neuroanatomical severity, defined as the negative participant average EB adjusted W-score. Points are coloured according to subtype. **(B)** Kernel density distributions of PC1 scores for the complete AUD sample and by cluster. **(C)** Cross fitted AUC for predicting nested outer fold profile assignments using global mean W-score, PC1, or global mean W-score combined with regional deviations. Error bars represent 95% site bootstrap intervals.

In within site cross fitted classification of the nested outer fold assignments, PC1 alone predicted the two cluster subtypes with an AUC of 0.979, while the model using global mean W-score alone achieved an AUC of 0.977. Adding regional deviations from each participant’s global mean adjusted W-score increased the AUC to 0.980(ΔAUC=0.003, 95% interval=-0.002-0.009, Fig.2C). Hartigan’s dip test found no evidence for multimodality for either measure (PC1 scores p=1.000, global mean W-score: p=0.896). Kernel density estimates identified a single mode for both measures. Although additional components could be fitted using two and three component univariate Gaussian mixture models, these components primarily captured skewness and distributional tails rather than separated density peaks. See Supplementary Results 2.2 and 2.4 for severity cantered clustering and covariance preserving analyses.

Collectively, these findings indicate that the subtypes predominantly represented participants at different positions along a continuous axis of overall neuroanatomical volume, with little additional discrimination provided by the detailed regional pattern.

### 3.4. The cortical PC1 loading pattern was associated with normative glutamatergic and endocannabinoid receptor architecture, but not cognitive maps

Four receptors - glutamatergic NMDA, two mGluR5 and CB1 receptor availability - had positive spatial associations with cortical PC1 loading pattern that survived FDR correction, suggesting that cortical regions with strong contributions to worsening neuroanatomical severity tended to have higher values in normative glutamatergic and endocannabinoid receptor maps (Fig. 3). No such associations were evident for GABA-A, μ-opioid and dopamine D_2_ receptors.

**Figure 3:**
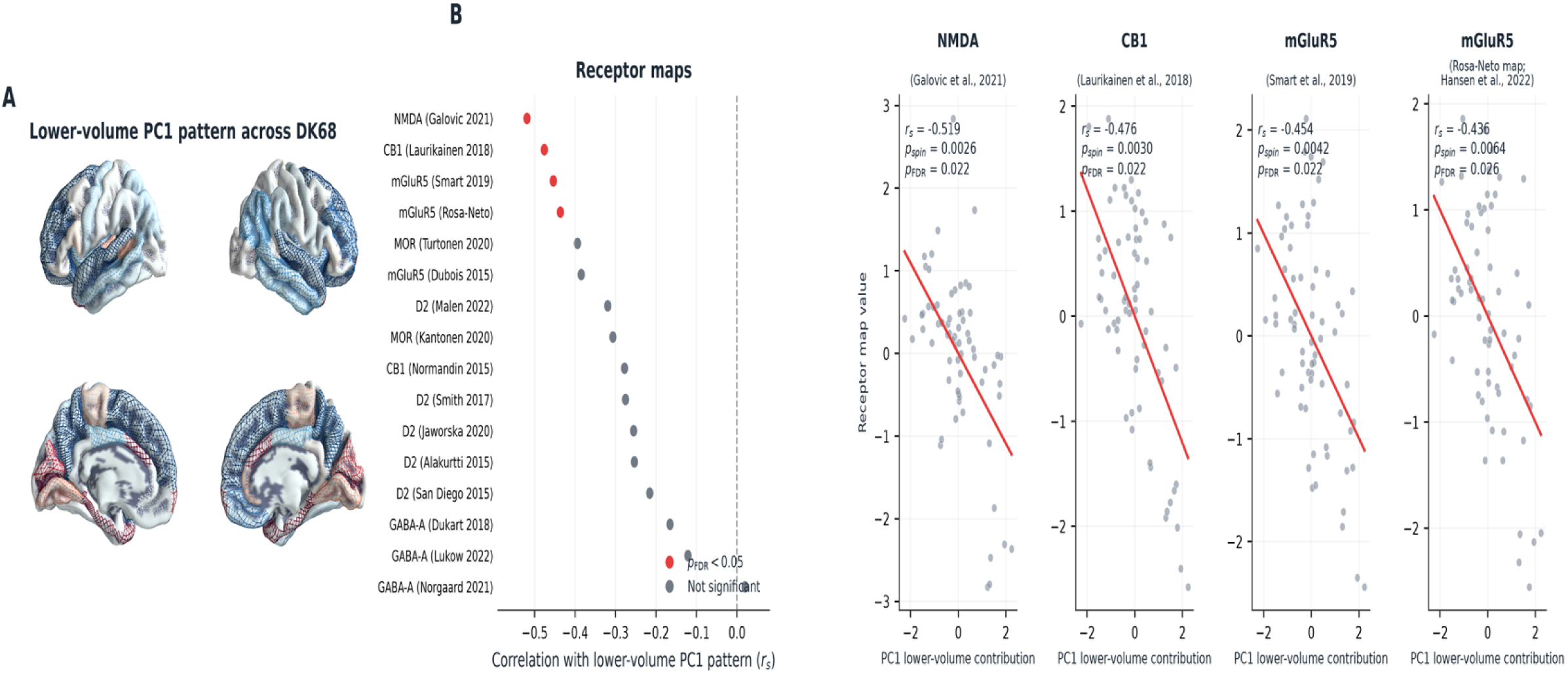
Cortical molecular annotation of the continuous neuroanatomical axis. **(A)** Cortical surface representation of PC1 regional loading pattern across the 68 Desikan-Killiany cortical parcels. PC1 was oriented so that warmer colours indicate regions contributing more strongly to volume reduction towards the more severe end of the neuroanatomical continuum, whereas cooler colours indicate weaker or opposing regional contributions. **(B)** Spearman correlations between the cortical PC1 loading pattern and the molecular maps. Red points indicate associations that survived FDR correction across the 16 maps (p_FDR_<0.05) whereas grey points indicate associations that did not survive correction. **(C)** Representative spatial associations for the NMDA, CB1 and mGluR5 receptor maps. Each point represents one Desikan-Killiany cortical parcel, and red lines show the associated monotonic association for visualisation. P_spin_ values were calculated using 10,000 spatial rotations preserving cortical spatial autocorrelation. p_FDR_ values were adjusted across the receptor maps. Cortical values were standardised across parcels for visualisation only.

No significant spatial association was identified between the cortical PC1 loading pattern and the NeuroSynth cognitive maps. The 1^st^ PLS component showed a correlation of r=0.542 with the cortical PC1 loading pattern and accounted for 29.3% of its spatial variance. However, this association did not reach statistical significance (p_spin_=0.187). The associated cross block was covariance was also not significant relative to its spatial null distribution (p_spin_=0.421).

## 4. Discussion

In this study, we used HC referenced normative modelling to investigate neuroanatomical heterogeneity in AUD. We initially identified two neuroanatomical subtypes; one relatively close to the healthy normative range and another characterised by widespread lower-than-expected volumes. However, contrary to our original hypothesis that discrete neuroanatomical subtypes exist in AUD, the subtypes primarily reflected poles along a continuous neuroanatomical axis rather than discrete populations. The spatial distribution of this severity axis was associated with normative NMDA, CB1 and mGluR5 receptor maps, whereas no significant associations between cognitive-functional maps and the axis were observed. Our findings suggest structural heterogeneity in AUD may be better characterised as a continuous dimension of neuroanatomical structural variation rather than discrete structural subtypes.

### 4.1. Neuroanatomical heterogeneity exists within AUD

Our clustering analysis identified two subtypes differing in overall neuroanatomical brain volume. The widespread lower volume profile of subtype 2 showed its largest differences in frontal, temporal, orbitofrontal, insular, hippocampal and parietal regions. This pattern is broadly consistent with previous structural imaging studies in AUD, which have identified lower cortical and subcortical measures across frontal, temporal and limbic regions, including the hippocampus and amygdala (Momenan et al., 2012; Zahr & Pfefferbaum, 2017; Chye et al., 2020).

Therefore, regions contributing most strongly to subtype 2 aligned with established AUD-related structural pathology. Individuals varied substantially in how strongly they expressed this pattern, consistent with broader clinical heterogeneity in AUD (Litten et al., 2015). Some of this variability may reflect recovery differences, since longitudinal neuroimaging studies have shown partial structural during sustained abstinence (Parvaz et al., 2022). Therefore, individuals closer to the normative range (i.e., subtype 1) may differ in recovery or resilience rather than simply alcohol related injury. Variability may also reflect differences in AUD severity or exposure to other toxic insults, however, consistent phenotype data was not available across sites to test this. Longitudinal imaging will be required to establish whether movement along the neuroanatomical axis accompanies continued alcohol exposure, abstinence, or recovery.

Subtype 2 may be relevant to ARBD, given the greater burden of lower-than-expected brain volumes in regions supporting memory, executive and other cognitive processes (Chanraud et al., 2007; Harper, 2009). Chronic alcohol exposure and associated factors such as thiamine deficiency can produce a spectrum of structural and functional abnormalities, with considerable variability in their neurological and cognitive consequences (Zahr et al., 2011; Ridley et al., 2013). However, this lower volume profile is not sufficiently pathognomonic to diagnose ARBD. Rather, individual positioning along the continuum may provide a candidate neuroanatomical phenotype that future studies can evaluate against cognitive and functional measures associated with clinically significant ARBD.

### 4.2. The two neuroanatomical subtypes reflect a continuum of regional brain volume

Although the clustering analyses identified two subtypes, additional analyses suggested that clustering separated individuals according to the overall severity of their neuroanatomical abnormalities. While contrary to our hypothesis that separate structural subtypes may exist within AUD, these findings align with work showing that clustering algorithms can return apparently meaningful partitions even when no underlying multi-cluster structure is present (Adolfsson et al., 2019; Gao et al., 2023). Nunes et al. suggested that psychiatric heterogeneity can be represented using both clustering and dimensional approaches and that case-control classifications may obscure substantial interindividual variability. Therefore, our findings suggest that the two subtypes are better interpreted as descriptive divisions of an underlying continuum of neuroanatomical volume rather than evidence for two distinct biological forms of AUD (Nunes et al., 2020).

Interestingly, our result of a lack of volumetric subtypes differs from recent functional MRI work in AUD. For example, Brucar et al. (2026) identified reproducible resting state functional connectivity (FC) subtypes associated with different behavioural subtypes (Brucar et al., 2026). One explanation for the presence of functional, but not structural subtypes, is that FC captures disruptions in network organisation, whereas the present structural MRI described the deviation in volume of individual brain regions (Bottino et al., 2025; Brucar et al., 2026).

Therefore, future multimodal analyses could establish whether functional subtypes correlate to positions along this structural severity dimension or instead capture independent dimensions of heterogeneity.

### 4.3. The continuous neuroanatomical axis is associated with NMDA, CB1 and mGluR5 receptor architecture

The molecular annotation analysis showed that cortical regions contributing more strongly to worsening neuroanatomical severity had greater normative availability of NMDA, CB1 and mGluR5 receptors. This is broadly consistent with previous evidence implicating glutamatergic and endocannabinoid signalling in AUD (Goodwani et al., 2017; Serrano and Natividad, 2022). Ethanol modulates both excitatory glutamatergic and inhibitory GABAergic signalling (Abrahao, Salinas, Lovinger, 2017). However, no association between GABA-A receptor availability and the axis was observed, suggesting the glutamatergic pattern observed is not simply a general excitatory-inhibitory imbalance. Chronic exposure produces adaptations across ionotropic and metabotropic glutamate systems that having been implicated in dependence, withdrawal and relapse (Goodwani et al., 2017). The mGluR5 association is particularly notable given PET studies reporting lower mGluR5 availability in predominantly limbic regions in recently abstinent individuals with alcohol dependence compared with HCs (Leurquin-Sterk et al., 2018). Preclinical studies also implicate mGluR5 signalling in alcohol related behaviour, with pharmacological antagonism reducing ethanol self-administration in animal models (Hodge et al., 2006). Moreover, acamprosate, an established pharmacotherapy for AUD, is thought to influence glutamatergic signalling, although its precise molecular mechanism and the extent of direct NMDA receptor involvement remain uncertain (Littleton, 2007). These findings provide biological context for the observed spatial correspondence, although they do not establish that mGluR5 alterations contributed causally to structural differences in AUD vs HC participants.

Similarly, the association with CB1 is consistent with the role of the endocannabinoid system in alcohol reward, reinforcement, and neuroadaptation (Pava and Woodward, 2012; Parsons and Hurd, 2015). However, no spatial associations survived multiple comparison corrections for the μ-opioid or dopamine D_2_ receptor maps, despite their roles in reward circuitry. We attribute this to their predominantly subcortical distribution relative to cortical regions analysed. Human PET studies have reported differences in CB1 receptor availability in both chronic alcohol use and abstinence, although findings are not consistent across studies (Ceccarini et al., 2014). Moreover, while CB1 signalling has attracted interest as a therapeutic target in AUD, translation from preclinical studies has been difficult. While CB1 antagonism reduced alcohol related behaviours in experimental models, clinical trials of rimonabant did not demonstrate significant reductions in relapse or alcohol self-administration (Soyka et al., 2008). Therefore, spatial association with CB1 architecture should not be interpreted as evidence that CB1-directed treatment would be effective in individuals with greater neuroanatomical severity.

Collectively, these molecular systems may have some translational and mechanistic relevance. The present findings provide hypotheses for future mechanistic studies rather than evidence for treatment stratification. An important consideration for future work is that the receptor maps were derived from independent normative samples and do not represent altered receptor availability due to AUD. Instead, the analysis shows that regions contributing more to neuroanatomical severity spatially overlap with regions that typically have greater availability of NMDA, CB1, or mGluR5 receptors. Future studies combining structural imaging with PET or magnetic resonance spectroscopy would be required to determine whether these molecular systems directly contribute to structural differences from HC.

### 4.4. No significant spatial association between the cognitive maps and neuroanatomical axis

We did not identify any statistically significant correlations between the neuroanatomical axis and the cognitive-functional maps. NeuroSynth maps represent meta-analytic patterns of task related activation from independent samples and do not measure cognitive performance in the original AUD sample (Yarkoni et al., 2011). Therefore, the absence of significant spatial correspondence should not be interpreted as evidence that neuroanatomical axis is unrelated to cognition. Moreover, the present analysis used a relatively coarse 68 region cortical parcellation; consequently, the widespread pattern of structural severity may have limited correspondence with more spatially differentiated functional maps. Alternatively, the null result may reflect a genuine absence of spatial association between cognitive-functional topology and structural severity, and the present data cannot distinguish between these possibilities.

### 4.5. Strengths and Limitations

This study confers several strengths. The normative modelling approach quantified AUD brain volume relative to a healthy reference while accounting for age, sex, intracranial volume, FreeSurfer version and site, and suited the heterogeneous structure of a multisite consortium dataset. By modelling uncertainty for sites without local HC, it kept 1,131 AUD participants (55.5% of cases) from AUD-only sites, rather than excluding them or using cases to define the healthy reference. EB adjustment was used to reduce residual case site shifts before multivariate analysis. This approach addresses a recognised limitation of conventional harmonisation methods such as ComBat, which may struggle to separate site and diagnosis effects when these are strongly confounded. This is particularly important given evidence that multisite neuroimaging models can inadvertently learn scanner- or site-related variation rather than disease-related differences when site and diagnosis are unevenly distributed (Hahn et al., 2022).

One limitation to be considered is that the cross-sectional design means that lower-than-expected volumes cannot be interpreted as progressive atrophy or used to determine whether differences preceded or followed alcohol exposure. Second, clinical phenotyping differed across contributing cohorts, preventing consistent adjustment for factors such as alcohol exposure, abstinence, other substance uses and psychiatric comorbidity. Therefore, the present analyses cannot determine whether this dimension corresponds to AUD severity or ARBD. Third, technical differences between scanners cannot be completely removed despite site modelling and EB adjustment. Finally, the molecular annotation analyses were exploratory, restricted to the cortex and based on independent normative samples so these findings require replication in independent and more deeply phenotyped cohorts.

### 4.6. Conclusion

This study found neuroanatomical heterogeneity in AUD was organised primarily along a continuous neuroanatomical axis rather than discrete populations. Regions contributing most strongly to this axis spatially corresponded with normative NMDA, mGluR5 and CB1 receptor distributions, providing preliminary biological context. Future work should determine whether this structural severity dimension relates to cognition, functional impairment, alcohol exposure, abstinence and clinically characterised ARBD, and whether it adds clinically useful information beyond conventional AUD severity measures.

## DATA AND CODE AVAILABILITY

The code to perform the normative modelling, dimensionality reduction, and clustering described in this paper is available at: https://github.com/BriannaAus7/AUD-neuroanatomical-heterogeneity

## AUTHOR CONTRIBUTIONS

ST wrote the protocol. The concept for this manuscript was proposed by BA who designed the analytical approach, developed the software pipeline and carried out the analyses. BA, DLK, and ST wrote the paper. Figures were created by BA. All authors reviewed and then approved the final manuscript.

