## Supplementary Materials for "Mapping neuroanatomical heterogeneity in alcohol use disorder to assess whether structural variation is discrete or continuous"


Austin *et al.*

### 1. Methods

#### 1.1. Participants

AUD status was defined according to the diagnostic procedures of the original contributing studies. To protect the integrity of the healthy normative reference, participants originally designated as controls were excluded where available phenotypic information indicated clinically relevant alcohol involvement, including an Alcohol Use Disorders Identification Test score greater than 7, an Alcohol Dependence Scale score greater than 6, consumption exceeding 11 alcoholic drinks per week, a recorded AUD diagnosis, or two or more endorsed DSM-IV or DSM-5 alcohol-related criteria (e.g. DSM5 “mild” AUD). Participants were also excluded if information on case status, age or sex was unavailable; regional FreeSurfer measurements were incomplete; or age fell outside the range of 18–65 years.

Additional cohort specific exclusions removed participants whose primary condition did not represent the target AUD population. These included the HIV positive ALC126 cohort; bipolar disorder or Alzheimer’s disease cases from ALC142 and misclassified bipolar cases from ALC129 and ALC131; cocaine dependent rather than alcohol dependent cases from ALC109 and ALC118; and the nicotine use disorder ALC158 cohort.

#### 1.2. MRI acquisition and preprocessing

| Site | FS version | Scanner (make/model) | Field strength (T) | Sequence | TR (ms) | TE (ms) | Flip angle (°) | Acquisition matrix | Voxel size ($mm^3$) | Source citation(s) |
|---|---|---|---|---|---|---|---|---|---|---|
| ALC103 | 5.3.0 | Siemens Trio | 3 | ME-MPRAGE | 2530 | 1.64, 3.5, 5.36, 7.22 & 9.08 | 7 | 256 × 256 × 176 | 1 × 1 × 1 | Thayer et al. (2016), doi:10.1002/hbm.23172 |
| ALC104 | 5.3.0 | Siemens Trio | 3 | ME-MPRAGE | 2530 | 1.64, 3.5, 5.36, 7.22 & 9.08 | 7 | 256 × 256 × 176 | 1 × 1 × 1 | Claus et al. (2011), doi:10.1038/npp.2011.99 |
| ALC106 | 5.3.0 | Siemens Trio | 3 | Gradient Echo | 2530 | 3.66 | 7 | 256 × 256 | 1 × 1 × 1 | Ide et al. (2014) |
| ALC109 | 5.3.0 | Siemens Trio | 3 | MPRAGE | 2530 | 3.34 | 7 | 256 × 256 × 176 | 1 × 1 × 1 | Li et al. (2005); Li et al. (2008), doi:10.1038/sj.npp.1301568; Seo et al. (2017), doi:10.1002/jnr.23926 |
| ALC110 | 5.3.0 | Siemens Trio | 3 | MPRAGE | 2530 | 3.34 | 7 | 256 × 256 × 176 | 1 × 1 × 1 | Li et al. (2005); Li et al. (2008), doi:10.1038/sj.npp.1301568; Seo et al. (2017), doi:10.1002/jnr.23926 |
| ALC112 | 5.3.0 | Philips Intera | 3 | Gradient Echo | 9 | 3.6 | 8 | 256 × 231 × 170 | 1 × 1 × 1 | Sjoerds et al. (2013), Translational Psychiatry; Sjoerds et al. (2013), Psychological Medicine; Sjoerds et al. (2014), PLOS ONE |
| ALC115 | 5.3.0 | Siemens Prisma | 3 | *NR* | 300 | 3.03 | *NR* | 256 mm | 1 × 1 × 1 | bioRxiv 441089v1; doi:10.1111/adb.12766 |
| ALC117 | 5.3.0 | Philips Achieva | 3 | Gradient Echo | 8.17 | 3.8 | 8 | 240 × 240 × 220 | 1 × 1 × 1 | Korucuoglu et al. (2016), doi:10.1111/adb.12440 |
| ALC118 | 5.3.0 | Philips Intera | 3 | Gradient Echo | 9 | 3.5 | 8 | 256 × 256 × 170 | 1 × 1 × 1 | Schmaal et al. (2014), doi:10.1017/S0033291714000312 |
| ALC123 | 5.3.0 | Siemens Trio | 3 | MPRAGE | 1900 | 2.26 | *NR* | *NR* | 1 × 1 × 1 | PMID: 30581042 |
| ALC126 | 5.3.0 | Siemens Skyra | 3 | ME-MPRAGE | 2000 | 1.69, 3.55, 5.41, 7.27 | 7 | 256 × 256 | 1 × 1 × 1 | *NR* |

| Site | FS version | Scanner (make/model) | Field strength (T) | Sequence | TR (ms) | TE (ms) | Flip angle (°) | Acquisition matrix | Voxel size ($mm^3$) | Source citation(s) |
|---|---|---|---|---|---|---|---|---|---|---|
| ALC128 | 5.3.0 | GE Discovery | 3 | T1-weighted IR-prepared FSPGR (BRAVO) | 8.2 | 3.2 | 12 | 256 × 256 | 1 × 1 × 1 | Galandra et al. (2019), doi:10.1016/j.cortex.2019.01.004 |
| ALC129 | 5.3.0 | GE Discovery | 3 | T1-weighted IR-prepared FSPGR (BRAVO) | 8.2 | 3.2 | 12 | 256 × 256 | 1 × 1 × 1 | Galandra et al. (2019), doi:10.1016/j.cortex.2019.01.004 |
| ALC130 | 5.3.0 | GE Discovery | 3 | T1-weighted IR-prepared FSPGR (BRAVO) | 8.2 | 3.2 | 12 | 256 × 256 | 1 × 1 × 1 | Galandra et al. (2019), doi:10.1016/j.cortex.2019.01.004 |
| ALC131 | 5.3.0 | GE Discovery | 3 | T1-weighted IR-prepared FSPGR (BRAVO) | 8.2 | 3.2 | 12 | 256 × 256 | 1 × 1 × 1 | Galandra et al. (2019), doi:10.1016/j.cortex.2019.01.004 |
| ALC132 | 5.3.0 | GE Discovery | 3 | T1-weighted IR-prepared FSPGR (BRAVO) | 8.2 | 3.2 | 12 | 256 × 256 | 1 × 1 × 1 | Galandra et al. (2019), doi:10.1016/j.cortex.2019.01.004 |
| ALC133 | 5.3.0 | GE Discovery | 3 | T1-weighted IR-prepared FSPGR (BRAVO) | 8.2 | 3.2 | 12 | 256 × 256 | 1 × 1 × 1 | Galandra et al. (2019), doi:10.1016/j.cortex.2019.01.004 |
| ALC134 | 5.3.0 | Siemens Trio | 3 | MPRAGE | 1200 | 2.66 | 12 | 256 × 256 | 1 × 1 × 1 | Oh et al. (2021); Oh et al. (2020); Gosnell et al. (2020) |
| ALC135 | 5.3.0 | GE Discovery | 3 | 3D T1-weighted | 7200 | 2.7 | *NR* | 256 × 256 × 256 | 1 × 1 × 1 | Logge et al. (2025), doi:10.1007/s00213-024-06656-z |
| ALC138 | 5.3.0 | Siemens Trio | 3 | 3D MPRAGE | 1900 | 2.52 | *NR* | 256 × 256 | *NR* | Zhornitsky et al. (2019), doi:10.1016/j.bpsc.2018.11.012 |
| ALC140 | 5.3.0 | Siemens Trio | 3 | MPRAGE | 2530 | 5.36 | 7 | 256 × 256 × 192 | 1 × 1 × 1 | Al-Khalil et al. (2021), doi:10.1111/acer.14614 |
| ALC141 | 5.3.0 | Siemens Prisma Fit | 3 | MPRAGE | 2300 | 2.26 | 8 | 256 × 256 × 192 | 1 × 1 × 1 | Mellick et al. (2024), doi:10.1111/acer.15419 |

| Site | FS version | Scanner (make/model) | Field strength (T) | Sequence | TR (ms) | TE (ms) | Flip angle (°) | Acquisition matrix | Voxel size ($mm^3$) | Source citation(s) |
|---|---|---|---|---|---|---|---|---|---|---|
| ALC142 | 5.3.0 | Siemens Trio | 3 | MPRAGE | 2300 | 2.26 | 8 | 256 × 256 × 192 | 1 × 1 × 1 | Mellick et al. (2023), doi:10.1001/jamapsychiatry.2023.2726 |
| ALC143 | 5.3.0 | Siemens Trio | 3 | MPRAGE | 2300 | 2.26 | 8 | 256 × 256 × 192 | 1 × 1 × 1 | Mellick et al. (2023), doi:10.1001/jamapsychiatry.2023.2726 |
| ALC144 | 5.3.0 | Siemens Magnetom Trio | 3 | MPRAGE | 2300 | 3.03 | 9 | 256 × 256 | 1 × 1 × 1 | *NR* |
| ALC145 | 5.3.0 | Philips Ingenia | 3 | 3D T1-weighted turbo field echo | 7 | 3.2 | 8 | *NR* | 1 × 1 × 1 | Perini et al. (2020), doi:10.1038/s41386-019-0565-7 |
| ALC146 | 7.3.2 | Siemens Trio TiM | 3 | MPRAGE | 2300 | 3.03 | 9 | 256 × 256 × 176 | 1 × 1 × 1 | Vollstädt-Klein et al. (2011), doi:10.1016/j.biopsych.2010.12.016 |
| ALC147 | 7.3.2 | Siemens MAGNETOM Trio with TIM | 3 | MPRAGE | 2300 | 3.03 | 9 | 256 × 256 × 192 | 1 × 1 × 1 | De Santis et al. (2019), doi:10.1001/jamapsychiatry.2019.0318 |
| ALC148 | 7.3.2 | Siemens Trio TiM | 3 | MPRAGE | 2300 | 3.03 | 9 | *NR* | *NR* | Gerchen et al. (2021), doi:10.1002/hbm.25201 |
| ALC150 | 5.3.0 | GE Discovery | 3 | 3D T1-weighted | 7200 | 2.7 | *NR* | 256 × 256 × 256 | 1 × 1 × 1 | Logge et al. (2021), doi:10.1007/s00213-019-05192-5 |
| ALC151 | 5.3.0 | GE Discovery | 3 | 3D T1-weighted | 7200 | 2.7 | *NR* | 256 × 256 × 256 | 1 × 1 × 1 | Logge et al. (2025), doi:10.1007/s00213-025-06745-7 |
| ALC153 | 7.3.2 | Siemens Prisma Fit | 3 | MPRAGE | 1900 | 2.26 | *NR* | 256 × 256 | *NR* | Burnette et al. (2020), doi:10.1186/s13063-020-04670-y |
| ALC154 | 7.3.2 | Siemens MAGNETOM Trio | 3 | MPRAGE | 2300 | 3.3 | 9 | 256 × 256 | 1 × 1 × 1 | Bach et al. (2019), doi:10.1111/adb.12571; Zois et al. (2017), doi:10.1016/j.eurpsy.2017.07.013 |
| ALC155 | 7.3.2 | Siemens Trio | 3 | T1-weighted 3D MPRAGE | 2300 | 3.03 | 9 | *NR* | 1 × 1 × 1 | PMID: 29090683 |
| ALC156 | 7.3.2 | Siemens MAGNETOM Trio with TIM | 3 | MPRAGE | 2300 | 3.03 | 9 | *NR* | 1 × 1 × 1 | Karl et al. (2021), doi:10.1007/s00213-021-05842-7; Grundinger et al. (2022), doi:10.1007/s00213-022-06137-1; Gerhardt et al. (2022), doi:10.1093/alcalc/agab079 |

| Site | FS version | Scanner (make/model) | Field strength (T) | Sequence | TR (ms) | TE (ms) | Flip angle (°) | Acquisition matrix | Voxel size ($mm^3$) | Source citation(s) |
|---|---|---|---|---|---|---|---|---|---|---|
| ALC157 | 7.3.2 | Siemens Prisma Fit | 3 | 3D MPRAGE | 2000 | 3.03 | 9 | *NR* | 1 × 1 × 1 | Gerhardt et al. (2023), doi:10.1111/adb.13251; Türkmen et al. (2024), doi:10.1111/adb.13438 |
| ALC160 | 7.3.2 | Siemens Prisma | 3 | MPRAGE | 2530 | 1.74 | 7 | 256 × 256 × 176 | 1 × 1 × 1 | Grodin et al. (2021), doi:10.1038/s41398-021-01478-5; Grodin et al. (2023), doi:10.1080/00952990.2022.2124918 |
| ALC161 | 7.3.2 | Siemens Prisma | 3 | MPRAGE | 2530 | 1.74 | 7 | 256 × 256 × 176 | 1 × 1 × 1 | Grodin et al. (2021), doi:10.1038/s41398-021-01478-5; Grodin et al. (2023), doi:10.1080/00952990.2022.2124918 |
| ALC165 | 7.3.2 | Siemens MAGNETOM Trio with TIM | 3 | 3D MPRAGE | 2300 | 3.03 | 9 | *NR* | 1 × 1 × 1 | Vollstädt-Klein et al. (2010), doi:10.1111/j.1530-0277.2010.01149.x; Ende et al. (2013), doi:10.1111/acer.12149; Vollstädt-Klein et al. (2010), doi:10.1111/j.1360-0443.2010.03022.x |
| ALC166 | 7.3.2 | Siemens | 3 | MPRAGE | 2000 | 2.01 | 8 | 256 × 256 × 208 | 1 × 1 × 1 | Bach et al. (2024), doi:10.1016/j.biopsych.2023.08.024 |
| ALC167 | 7.3.2 | Siemens MAGNETOM 3.0T XR Numaris | 3 | MPRAGE | 2000 | 2.01 | 8 | 256 × 256 × 208 | 1 × 1 × 1 | Boroumand-Jazi et al. (2026), doi:10.1111/adb.70123 |
| ALC168 | 7.3.2 | Siemens TrioTim | 3 | MPRAGE | 2300 | 3.03 | 9 | 256 × 256 | 1 × 1 × 1 | Unpublished |

**Table S1. MRI acquisition characteristics across contributing sites.** Scanner manufacturer and model, magnetic field strength, acquisition sequence, TR, TE, flip angle, acquisition matrix, voxel size and source citation are reported for each site where available. Values reflect information supplied by the contributing cohorts or published study protocols. NR indicates not reported. Note. ALC158 is not shown because the nicotine-focused cohort was excluded from the final analysis. Head coil information was not available in the supplied acquisition metadata. TR and TE are expressed in milliseconds; entries recorded in seconds in the source metadata were converted where identifiable. Source citations are abbreviated to author-year and DOI/PMID where available. *FS, FreeSurfer; *NR, not reported; *TE, echo time; *TR, repetition time; *AUD, Alcohol Use Disorder; *HC, healthy control

#### 1.3. Empirical Bayes adjustment for residual case site shifts

Although the HC derived normative models accounted for acquisition site through partially pooled random intercepts, a local HC site effect could not be estimated for sites without HCs and residual scanner, or cohort related variation could remain in the AUD participant W-score. Therefore, an Empirical Bayes (EB) partial pooling method used to estimate and reduce residual case site shifts for each ROI.

For ROI $r$, the global mean W-score across AUD participants was

$$\overline{W}_{\cdot r} = \frac{1}{N}\sum_{i=1}^{N} W_{ir}$$

and the mean W-score at site $s$ was

$$\overline{W}_{sr} = \frac{1}{n_s}\sum_{i:s(i)=s} W_{ir}$$

The observed site-specific deviation from the global AUD mean was defined as

$$d_{sr} = \overline{W}_{sr} - \overline{W}_{\cdot r}$$

The pooled within site variance was estimated as

$$\hat{\sigma}^2_{r,\text{within}} = \frac{\sum_{s=1}^{S}\sum_{i:s(i)=s}(W_{ir} - \overline{W}_{sr})^2}{N - S}$$

where $N$ represents the number of AUD participants and $S$ the number of represented sites.

The observed between site variance was calculated from the site-specific deviations $d_{sr}$. To reduce inflation of the between site variance arising from within site sampling, the expected sampling noise contribution was subtracted:

$$\hat{\tau}^2_{r,\text{case}} = \max\left[\text{Var}_s(d_{sr}) - \hat{\sigma}^2_{r,\text{within}}\left(\frac{1}{S}\sum_{s=1}^{S}\frac{1}{n_s}\right), \epsilon\right]$$

where $\epsilon$ was a small positive variance floor.

The sample size dependent EB shrinkage factor was then

$$\kappa_{sr} = \frac{\hat{\tau}^2_{r,\text{case}}}{\hat{\tau}^2_{r,\text{case}} + \hat{\sigma}^2_{r,\text{within}}/n_s}$$

and the partially pooled residual site effect was estimated as

$$\hat{b}_{sr}^{EB} = \kappa_{sr} d_{sr}$$

Therefore, deviations estimated from smaller sites were shrunk more strongly towards zero, whereas deviations from larger sites received less shrinkage.

Finally, the adjusted W-score was defined as

$$W_{ir}^{(\lambda)} = W_{ir} - \lambda \hat{b}_{s(i),r}^{EB},\ \lambda \in \{0, 0.25, 0.50, 0.75 , 1.00\}$$

where $\lambda$ controlled the strength of the residual site correction. A value of $\lambda = 0$ retained the original normative W-scores, whereas $\lambda = 1$ removed the full EB estimated residual site shift. Intermediate values represented partial adjustment. As the estimated site shifts were partially pooled, this approach did not force the mean W-score at every site to zero.

Correction strength was selected using five-fold cross validation in which participants were distributed across folds separated within site. For each value of $\lambda$ , the EB adjustment, UMAP and clustering model were fitted using training participants only.

The prespecified decision rule first retained correction strengths for which the pooled out of fold association between cluster subtype assignment and site was Cramér's $V \leq 0.15$. Among eligible strengths, the value within the greatest fold size weighted mean held out silhouette score was selected. If no correction strength met the threshold, the correction strength with the smallest out of fold site Cramer’s V was selected, with held out silhouette used as a secondary criterion. EB correction strength was reselected within each outer training sample of the nested clustering analysis.

#### 1.4. Held out normative calibration and W-score denominator sensitivity

Normative calibration was evaluated using five-fold cross fitting among HC. Participants were allocated to folds separately within site. For each fold, all 88 mixed effects models were refitted using the remaining HCs and applied to held out controls. Calibration was summarised by the mean, standard deviation, skewness, excess kurtosis and proportion of W-scores outside +/ 1.96 for each region and site. Heteroscedasticity was assessed by Spearman correlation between absolute held out W-scores and fitted values in each region, with Benjamini Hochberg FDR correction across 88 regions.

In the primary analysis, W-scores for AUD participants from sites without healthy controls used the predictive denominator:

$$\sqrt{\hat{\sigma}_r^{2} + \hat{\tau}_r^{2}},$$

whereas scores for participants from HC contributing sites used the residual denominator $\hat{\sigma}_r$.

Here, $\hat{\sigma}_r^{2}$ represents the estimated residual variance for region r, and $\hat{\tau}_r^{2}$ represents its estimated between site random intercept variance. To assess whether this difference in W-score scaling influenced the findings, a sensitivity analysis recalculated all case W-scores using the common residual denominator $\hat{\sigma}$ . Empirical bayes adjustment, UMAP and the selected clustering model were then refitted. Agreement with the primary solution was quantified using the adjusted Rand index and optimally aligned assignment agreement. Global and regional W-score variances were also compared between HC contributing and AUD case only sites.

#### 1.5. Nested selection of dimensionality reduction and clustering

Model selection used three outer folds and three inner folds, with participants distributed separately within each site. Each outer split used approximately two thirds of participants for training and one third for testing; each inner split similarly used approximately two thirds of the outer-training sample for fitting and one third for validation. Every participant received an outer fold label from a pipeline for which that participant was excluded from EB estimation, UMAP fitting, clustering selection and hyperparameter selection. A separate five-fold cross validation across the complete case sample selected a deployable pipeline for descriptive refitting to all cases.

The candidate grid contained 252 complete pipelines per fold. UMAP dimensions were 10, 15 or 20 whilst numbers of neighbours were 15 or 30, and minimum distance was 0. Agglomerative clustering, K means, spectral clustering and Gaussian mixture models (GMMs) were assessed for K=2-6. Agglomerative models used Ward or complete linkage, GMMs used tied or diagonal covariance, and spectral clustering used a 10-neighbour graph. HDBSCAN was assessed as a distinct density-based method using minimum cluster sizes of 30, 50, 80 or 120 and minimum samples values of 5, 10 or 20.

EB adjustment and UMAP were fitted in training data only. Model selection used three outer folds and three inner folds, with participants allocated separately within site to preserve site composition across folds. In each outer split, two thirds of participants were used for training (n=1,358) and one third were held out for testing (n=679). Within each outer training sample, three-fold inner cross validation used two thirds for model fitting (n=905) and one third for validation (n=453). Exact fold sizes varied slightly because allocation was performed within site. Held out data were transformed with the fitted objects. For models without native out of sample prediction, a 15 nearest neighbour classifier fitted to the training embedding assigned held out labels. Prediction strength compared pairwise co membership under the training derived prediction with an independent clustering of the held out embedding. A candidate was viable when every cluster contained at least 5% of participants and, for HDBSCAN, no more than 10% of participants were labelled as noise. Among viable candidates with pooled site Cramer's $V \leq 0.15$, mean held out prediction strength was maximised, followed by held out silhouette score. If no pipeline met the site threshold, site association was minimised before prediction strength. The selected specification was refitted to all 2,037 cases with seed 42. Since numerical cluster labels are arbitrary and can reverse between model fits, labels were reordered after each fit to ensure consistent comparison across folds, seeds, and bootstrap samples. The group with the lower participant average EB adjusted W-score was assigned with the same label throughout.

#### 1.6. Evaluating clustering stability and unseen site generalisability

Initialisation robustness was assessed across 20 seeds (42–61) using Adjusted Rand index (ARI) relative to the selected full sample solution. Resampling stability was assessed with

10,000 site stratified participant bootstrap samples. Participants were sampled with replacement within site, preserving the observed site sample sizes. Each replicate began with the original case level LME W-score matrix and refitted EB adjustment, UMAP and the selected clustering model; the UMAP embedding was not held fixed. Stability was summarised using ARI, aligned assignment agreement and subtype specific Jaccard indices. Percentile intervals were defined by the 2.5th and 97.5th percentiles.

A permutation based negative control analysis was done to assess whether the observed cluster separation could arise artificially from the analysis pipeline. Values within each ROI were independently shuffled across participants to preserve the distribution of every regional W-score. EB adjustment, UMAP and clustering were refitted for each of 100 null datasets. A one-sided empirical p value was calculated as $(1+m) / (1+B)$, where m was the number of permuted datasets with a silhouette score at least as large as the observed score and $B=100$. The + 1 one correction ensured a valid non-zero empirical p-value.

A covariance-preserving single-population null tested whether the apparent $K=2$ separation exceeded that expected from a single correlated population. The 88 EB adjusted W-scores were standardised, and 1,000 Gaussian datasets with the observed sample size and a Ledoit–Wolf regularised estimate of the observed feature covariance were generated. K-means $K=2$ and 20 initialisations was fitted independently to the observed and each simulated dataset in the original 88-dimensional space. The cluster index was calculated as the within-cluster sum of squares divided by the total sum of squares, with smaller values indicating stronger separation. The lower. tail empirical p-value was (1 + the number of null indices less than or equal to the observed index) / (1 + 1,000).

Generalisation to unseen sites was evaluated with 10-fold grouped cross validation in which complete sites, rather than individual participants, were held out. Consequently, participants from a test site were never used to estimate EB site shifts, fit UMAP, or the clustering model. As no case site EB shift was available for a test site, its expected shift was set to 0. Predicted labels were compared with the full sample solution using ARI and aligned assignment agreement. This analysis was kept separate from the within site folds used for model selection.

### 2. Results

#### 2.1. Normative model calibration and W-score scale sensitivity

Across 988 cross fitted healthy controls, the pooled held out W-score mean was 0.0006 and the standard deviation was 1.019. Median regional mean and standard deviation values were 0.0006 and 1.018, respectively, and a median 5.36% of scores per region lay outside ± 1.96. Absolute W-score magnitude was associated with fitted value after FDR correction in 51 of 88 regions, although the effects were generally small (median rho($\rho$)=0.072; maximum absolute rho ($\rho$)=0.193), indicating modest residual heteroscedasticity (Fig S1 and Table S2). Using a common residual denominator for all cases preserved 96.2% of assignments (ARI=0.853). In AUD-case only sites, the mean W-score changed from -0.324 to -0.356 and the mean absolute regional score change was 0.098 (Supplementary Fig. S3; Supplementary Tables S2-S3).

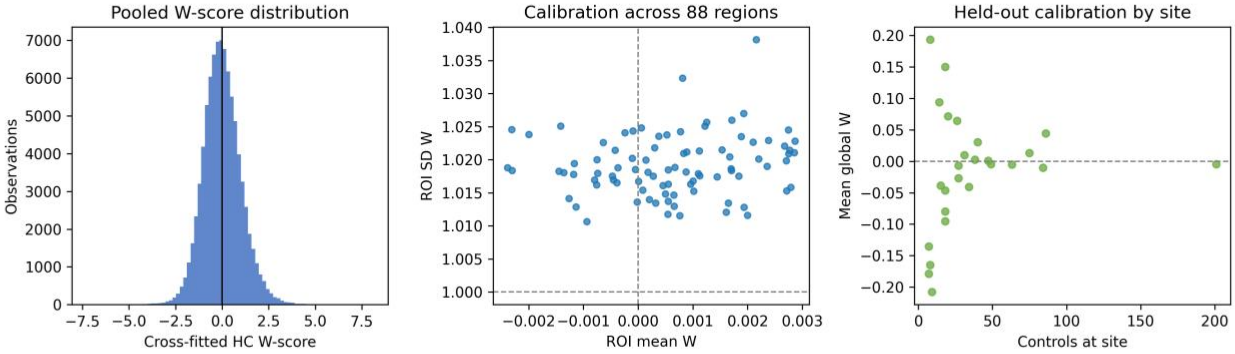


**Figure S1.** Five-fold cross fitted healthy control normative calibration. The panels show the pooled held out W-score distribution, regional calibration means and standard deviations and mean global held out W-score by site.

**Table S2. Five-fold cross fitted healthy control normative calibration summary.**

| Measure | Result |
| --- | --- |
| Healthy controls | 988 |
| Sites | 26 |
| ROIs | 88 |
| Pooled mean W-score | 0.0006 |
| Pooled SD | 1.019 |
| Median ROI proportion $\lvert W \rvert > 1.96$ | 5.36% |
| ROIs with FDR significant heteroscedasticity | 51/88 |

**Table S3. W-score denominator sensitivity.**

| Sample | n | ARI | Agreement | Mean absolute W change |
| --- | --- | --- | --- | --- |
| All cases | 2,037 | 0.853 | 96.2% | 0.055 |
| Control contributing sites | 906 | 0.847 | 96.0% | 0.000 |
| Case only sites | 1,131 | 0.857 | 96.3% | 0.098 |

The covariance preserving singles population null provided no evidence that the AUD data were more cluster-like than a correlated continuous population. The observed $K = 2$ cluster index was 0.884, compared with a mean of 0.850 across 1,000 covariance preserving Gaussian null datasets (95% null interval = 0.843-0.858; Fig S2).

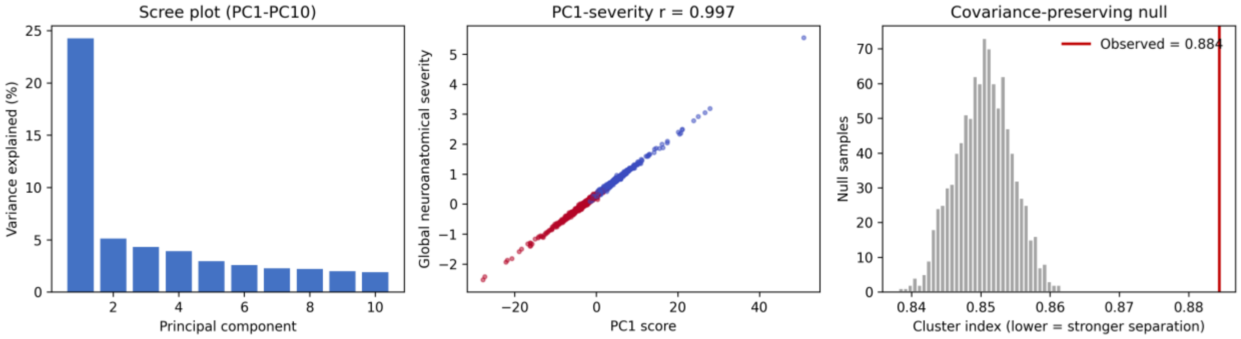


**Figure S2.** Continuous organisation analyses. The panels show the PC1-PC10 scree, the relationship between PC1 and the global mean, and the covariance preserving single population null distribution. Lower cluster index values indicates stronger separation.

#### 2.2. W-score denominator sensitivity

Replacing the predictive denominator used for case only sites with the common residual denominator preserved 96.2% of full sample assignments (ARI=0.853). Among the 1,131 cases from AUD-case only sites, the mean absolute regional W-score change was 0.098, and aligned assignment agreement was 96.3%. Therefore, the primary profile level conclusion was largely robust to the denominator choice, although the predictive denominator compressed score variance at case only sites (Fig. S3). After subtracting each participant's global mean across 88 regions, the full 252 candidate search selected K means with $K=2$, 20 UMAP components and 15 neighbours. Cross validated prediction strength was 0.854 and held out silhouette was 0.232 agreement with the primary labels was negligible (ARI=0.029; aligned agreement=58.7%; Fig. S3).

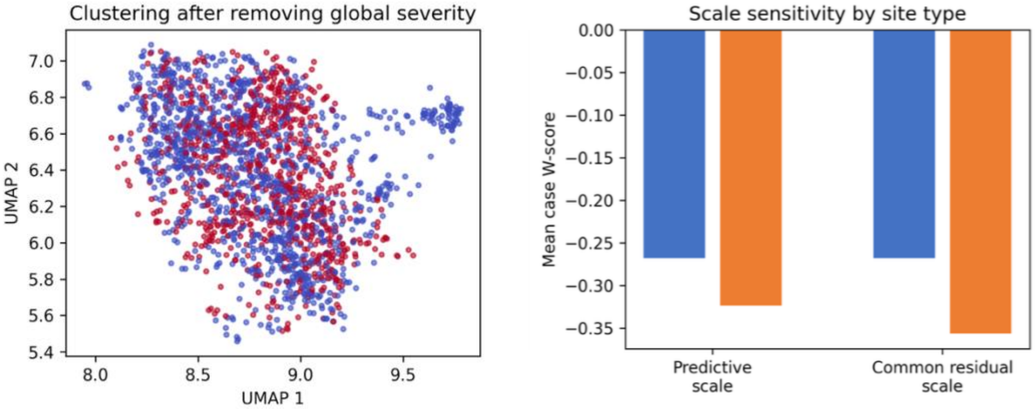


**Figure S3**. The panels show clustering after removal of participant level global mean W-score and mean W-scores under the predictive and common residual denominator definitions. Blue represents cases from HC contributing sites and orange represents AUD cases from AUD-case only sites.

#### 2.3. Residual site and covariate sensitivity

Across the 23 sites contributing both controls and cases, the negative global mean adjusted W-score was strongly heterogeneous (Cochran’s $Q = 403.8$, $df = 22$, $p<0.001$; $I^2 = 94.6\%$). Increasing EB strength reduced both raw and bias-corrected site association but also changed profile membership, particularly for the near-normative profile. Since EB shrinks each site’s AUD mean towards the global AUD mean, it may attenuate genuine between-site clinical differences as well as technical shifts. Site-level clinical composition was unavailable, so these sources of between-site variation could not be separated. In the unadjusted analysis, profile membership was not associated with FreeSurfer version (Cramér’s $V = 0.019$, $p = 0.398$). The continuous lower-volume measure remained associated with age (standardised $\beta = 0.102$, $p = 7.1 \times 10^{-6}$), sex ($\beta = 0.176$, $p = 2.69 \times 10^{-4}$) and eTIV ($\beta = 0.289$, $p = 6.23 \times 10^{-28}$), but not FreeSurfer version ($\beta = -0.034$, $p = 0.493$; Table S4). These exploratory residual associations were not used to define the profiles.

**Table S4. Exploratory residual associations with the continuous lower-volume measure.**

| Outcome | Predictor | Estimate | p value |
| --- | --- | --- | --- |
| Continuous lower volume measure | age | $\beta=0.102$ | $7.1 \times 10^{-6}$ |
| Continuous lower volume measure | sex_numeric | $\beta=0.176$ | $2.69 \times 10^{-4}$ |
| Continuous lower volume measure | etiv_scaled | $\beta=0.289$ | $6.23 \times 10^{-28}$ |
| Continuous lower volume measure | FreeSurfer version 7.3.2 | $\beta= -0.034$ | 0.493 |

**NB:** The continuous lower volume measure was defined as the negative participant mean EB-adjusted W-score. Higher values indicate a greater burden of lower-than-expected regional volume. Estimates are standardised coefficients from exploratory linear models and were not used to define the profiles.

#### 2.4. Age function selection and optimisation

The degree 1 B spline with 3 degrees of freedom had the greatest summed held out site Gaussian log likelihood across the 88 ROIs. The degree 3 and degree 2 alternatives with 3 degrees of freedom were 6.07 and 8.31 log likelihood units below the selected function, respectively.

All 88 random intercept normative models converged with positive estimated site variance and passed the encoded acceptance criteria. 87 models used Limited memory BFGS and 1 used conjugate gradient optimisation. No OLS fallback was used.

No FreeSurfer version coefficient survived FDR correction across the 88 ROIs (minimum $q=0.0715$).

#### 2.5. EB correction strength selection

Residual site association decreased as EB correction increased (Table S5). With no EB adjustment, out of fold subtype labels had Cramer's $V=0.524$ ($p=4.81 \times 10^{-94}$). Site association was $V=0.438$ at strength 0.25, $V=0.324$ at 0.50 and $V=0.190$ at 0.75 respectively. Full EB adjustment produced the smallest association ($V=0.128$, $p=0.674$) and a mean held out silhouette of 0.386. Therefore, the full EB ($\lambda=1.00$) was selected as it reached the threshold. The same strength was selected independently in all of the three outer training samples.

**Table S5: Cross validated EB correction strength correction.** EB adjustment strength is denoted by $\lambda$, where $\lambda = 0$ represents no case site adjustment and $\lambda = 1$ represents full EB adjustment. The held-out silhouette score measures cluster separation, with larger values indicating greater separation. P values were obtained from contingency table chi square tests.

| Correction strength, λ | Held out silhouette | Raw Cramer's V | Bias-corrected Cramer's V | p value |
| --- | --- | --- | --- | --- |
| 0.00 | 0.422 | 0.524 | 0.506 | $4.81 \times 10^{-94}$ |
| 0.25 | 0.411 | 0.438 | 0.416 | $5.05 \times 10^{-60}$ |
| 0.50 | 0.409 | 0.324 | 0.294 | $1.81 \times 10^{-26}$ |
| 0.75 | 0.381 | 0.190 | 0.133 | $4.43 \times 10^{-4}$ |
| 1.00 | 0.386 | 0.128 | 0.000 | 0.674 |

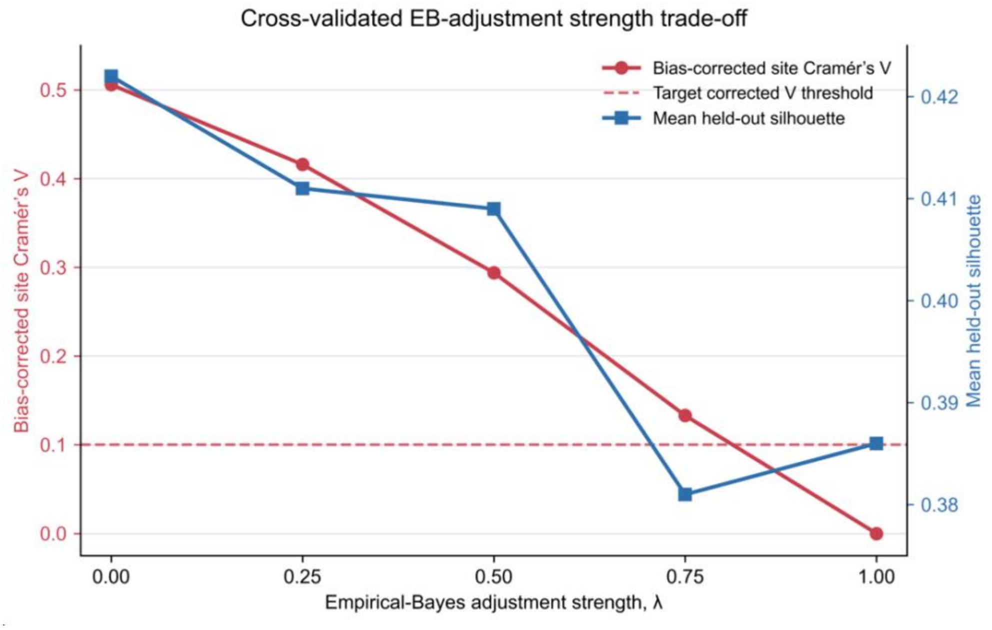


**Figure S4: Cross-validated trade-off between cluster separation and residual site association across EB adjustment strengths.** Mean held out silhouette scores are shown in blue, and Cramér's V values quantifying the association between out of fold subtype assignments and study site are shown in red. The horizontal dashed line represents the prespecified site association threshold of V=0.15.

#### 2.6. Nested selection of UMAP and clustering

The nested comparison assessed 252 complete pipelines per inner fold. Every outer fold selected K=2. The $1^{st}$ two folds selected K means after 10- and 15-dimensional UMAP, respectively. The $3^{rd}$ selected complete linkage Agglomerative clustering after 20-dimensional UMAP. Outer held out silhouette values were 0.403, 0.390 and 0.357 (mean = 0.384). The pooled outer fold labels were not associated with site (Cramer's V=0.129, p=0.651).

The separate five-fold comparison used to select the final clustering identified K-means with K=2, 15 UMAP components, 15 neighbours, and a minimum distance of 0 as the highest ranked solution. This model achieved a mean prediction strength of 0.976, and a mean held out silhouette was 0.403 and out of fold site Cramer's V was 0.113 ($p=0.926$). The best GMM was a two-component diagonal covariance model (prediction strength = 0.926; silhouette = 0.376; site V=0.124). The best spectral and agglomerative models had prediction strengths of 0.853 and 0.760, respectively. The greatest prediction strengths observed among viable solutions with K=3, 4, 5 and 6 were 0.780, 0.451, 0.631 and 0.580, respectively, compared with 0.976 for K=2. No HDBSCAN candidate met the maximum 10% noise criterion, even its smallest maximum noise fraction was 50.3%. These results supported the 2-cluster K-means model.

#### 2.7. Sensitivity analysis restricted to HC contributing sites

A sensitivity analysis was performed to determine whether the cluster subtypes were robust to restricting to cases from sites with HC only. The normative LME models remained trained on all 988 HC, while EB adjustment, UMAP and K means clustering were refitted using the 906 AUD cases from the 23 sites that contributed both HC and AUD participants. For the sensitivity analysis, the winning clustering solution was K means and the clustering identified 2 subtypes being subtype 1 (n=548, 60.5%) and subtype 2 (n=358, 39.5%) respectively, under the original clustering labels within the same restricted sample. Agreement between the primary and sensitivity analysis cluster assignments was 89.4% (ARI =0.621). The sensitivity analysis clustering solution had a silhouette score of 0.469 and showed no significant association with site (Cramér’s V=0.000, $p=0.485$). Regional profiles were strongly correlated between the primary and restricted solutions for both Subtype 1 ($r=0.930$) and Subtype 2 (($r=0.982$); Figure S5). The sensitivity analysis supported the reproducibility of the two subtypes profiles.

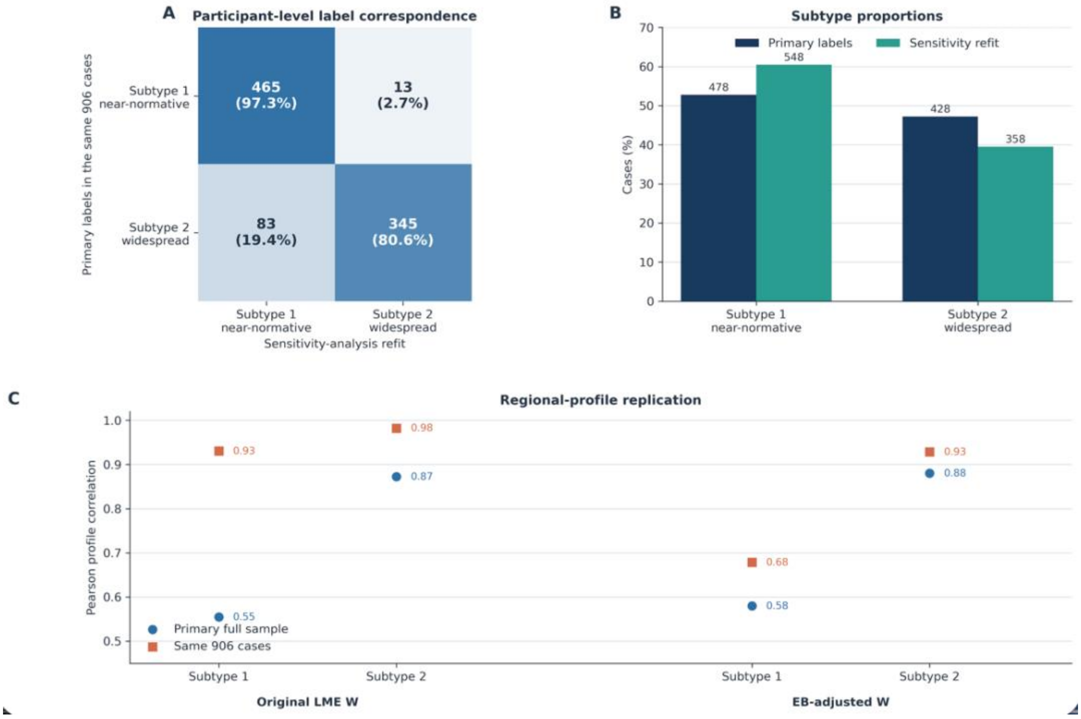

**Figure S5. Sensitivity analysis in HC contributing sites. (A)** Correspondence between the primary and sensitivity refit subtype assignments within the same 906 AUD participants. Cell percentages are calculated within each primary subtype. **(B)** Subtype proportions and participant counts under the primary assignments and sensitivity refit. **(C)** Pearson correlations between the regional profiles from the sensitivity refit and the primary solution. Blue circles compare the sensitivity profiles with profiles from the complete primary sample whilst orange squares compare profiles calculated using the 906 AUD participants. Results are shown on both the original signed LME W-score and EB adjusted W-score scales. *ARI = Adjusted Rand index; EB = empirical Bayes; LME = linear mixed effects.

In the sensitivity analysis, the regional subtype profile was broadly persevered compared to the full sample clustering (Figure S6). Across all 88 ROIs, correlations between the sensitivity analysis cluster profiles and the full primary sample profiles were $r=0.555$ for Subtype 1 and $r=0.872$ for Subtype 2. In both solutions, Subtype 1 remained comparatively close to the HC norm, whereas Subtype 2 showed consistently lower W-scores across temporal, frontal, orbitofrontal, parietal, insular, hippocampal and amygdala regions.

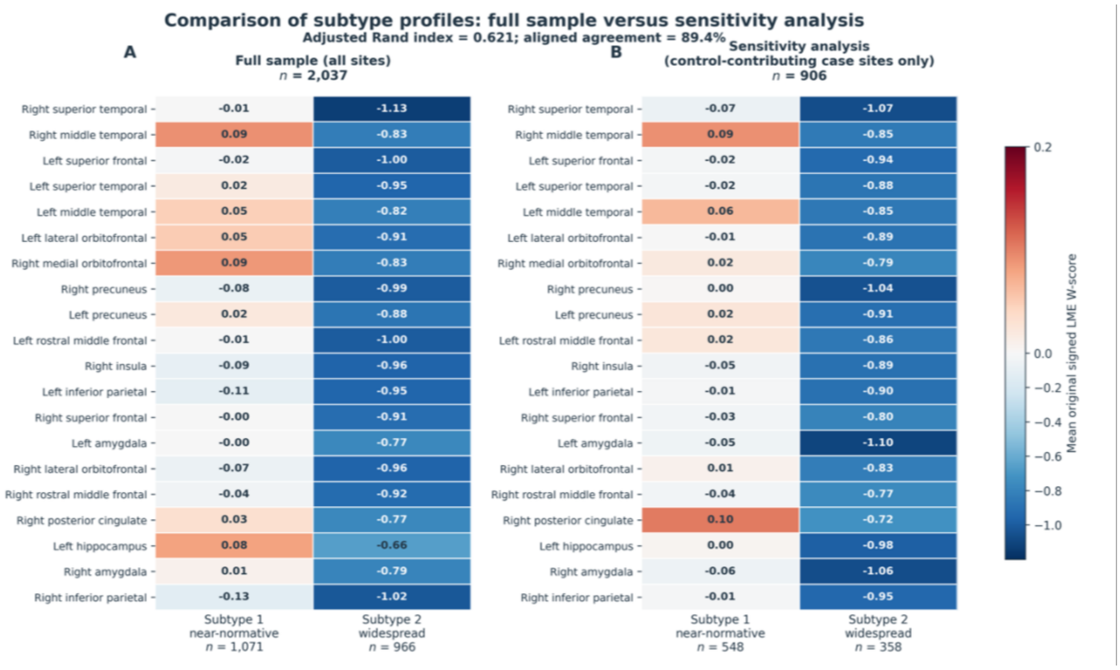



**Figure S6. Comparison of regional subtype profiles in the primary and sensitivity analysis.** Mean original LME W-scores are shown for the 20 ROIs with the largest absolute standardised between subtype differences in the primary full sample solution. (A) Regional profiles from the primary analysis (B) Regional profiles from the sensitivity analysis refit to the 906 AUD cases from the 23 sites that contributed both HC and AUD cases, Within the same AUD 906 participants, primary and sensitivity analysis refit assignments showed an ARI of 0.621 and aligned agreement of 89.4%. Across all 88 ROIs, matched sample regional profile correlations were $r=0.930$ for Subtype 1 and $r=0.982$ for Subtype 2.

#### 2.8. Most participants were clustered with confidence

Since K means does not estimate posterior membership probabilities, cluster assignment confidence was assessed using geometric measures in the selected 15-dimensional UMAP space. Overall, 99.6% of participants had a positive silhouette coefficient, with a median of 0.514. The median normalised centroid distance margin was 0.474, and 79.1% of participants had a margin of at least 0.25. Distance derived normalised entropy had a median of 0.509 with 48.4% of participants having entropy at or below 0.50, whereas 25.5% had entropy above 0.75 (Figure S7). Therefore, most participants were more similar to their assigned cluster than to the alternative cluster, although a small minority had relatively ambiguous cluster assignments.

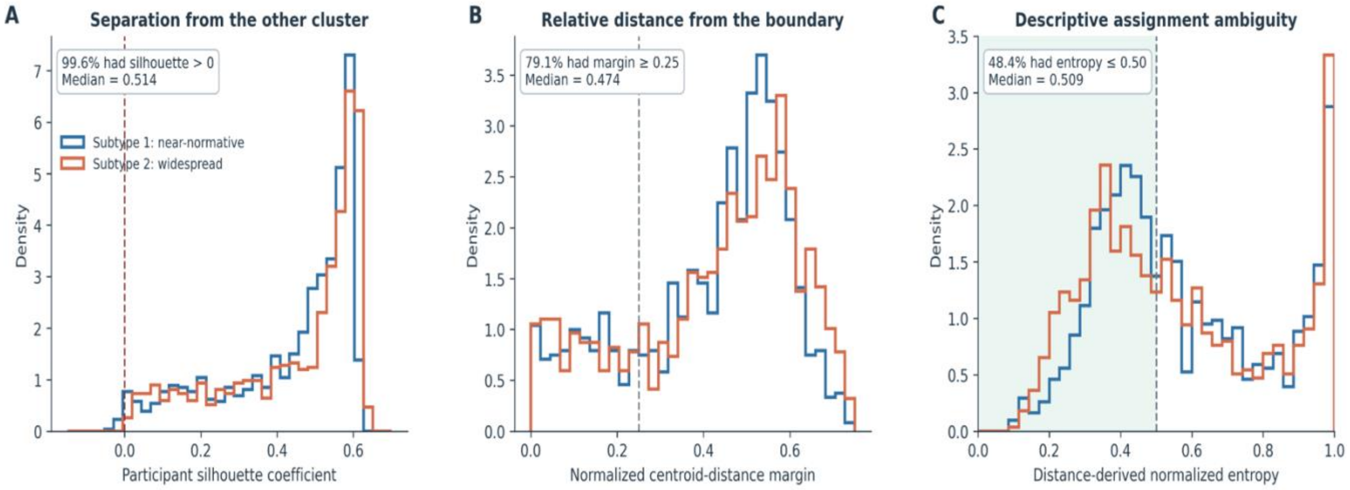


**Figure S7. Participant assignment confidence in the K means clustering solution.** (A) Distribution of participant silhouette coefficients, with positive values indicating greater similarity to the assigned subtype than to the alternative subtype. (B) Normalised difference between distances to the assigned and alternative centroids. Larger values indicate greater separation from the cluster boundary. (C) Normalised entropy calculated post hoc from inverse squared distances to the two K means centroids. Lower values indicate less ambiguous geometric assignments.

#### 2.9. Cluster stability, null model evaluation, and unseen site generalisation

The winning clustering model was robust to random initialisation. Across 20 random seeds, the mean ARI relative to the final full sample solution was 0.928 (range = 0.889-1.000). Site stratified bootstrapping showed more moderate stability. Across 10,000 bootstrap samples, the mean ARI was 0.579 (95% percentile interval = 0.471-0.671) and the mean aligned assignment agreement was 0.880 (95% interval = 0.843-0.910). Mean subtype specific Jaccard indices were 0.794 for subtype 1 (near normative) and 0.778 for subtype 2 (widespread lower volume). Therefore, the broad profile contrast was often recovered, but exact categorical membership was sensitive to resampling.

In the permutation based negative control analysis, the silhouette score (0.441) exceeded the scores from all 100 independently permuted datasets (null mean = 0.101, range = 0.088-0.118; ($p=0.0099$)). This indicates that cluster separation was dependant on regional structure in the original data rather than being produced solely by the dimensionality reduction and clustering. Generalisation to completely held out sites was weaker. 10-fold cross validation produced an ARI of 0.360 and an aligned assignment agreement of 80.0% relative to the full sample. Together with the bootstrap result, this suggests that the broad continuous lower-volume organisation was more reproducible than exact categorical profile assignments across resampled or unseen-site data.

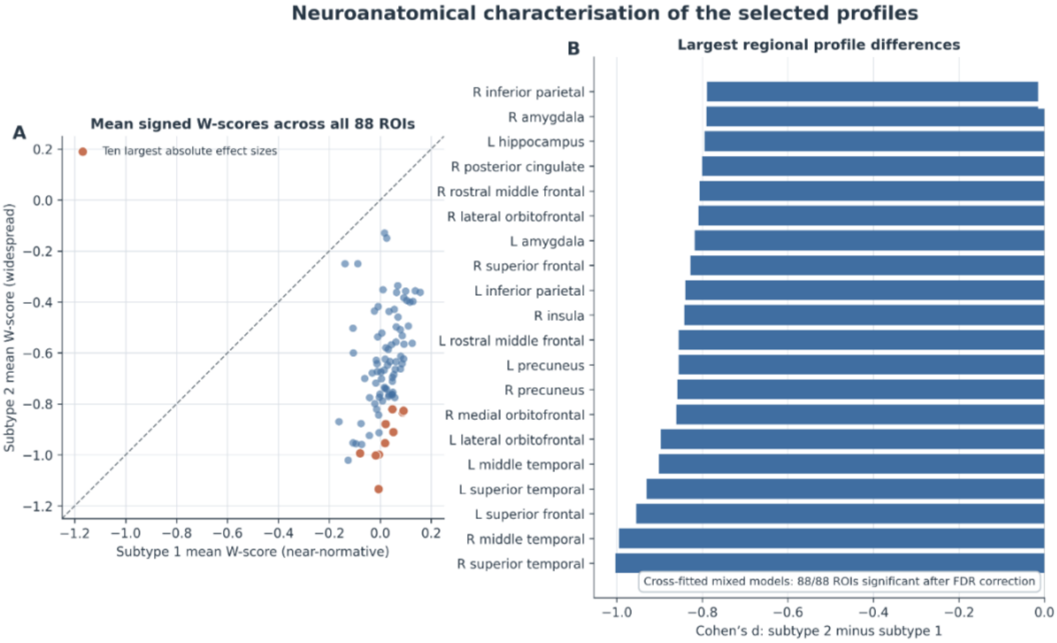


**Figure S8: Neuroanatomical characterisation of the selected profiles.** (A) Each point represents one of the 88 ROIs and compares its mean LME W-score in subtype 1 with that in subtype 2. The dashed line represents equality. Orange points identify the ten largest absolute standardised differences. (B) Cohen's d for the 20 largest regional differences, expressed as subtype 2 minus subtype 1. Negative values represent lower W-scores in the widespread profile.
